# Sequential assembly, hybridization, and product release in the archaeal RNA-guided DNA nuclease TasR

**DOI:** 10.64898/2026.11.30.770296

**Authors:** Zuzanna Macedońska, Chinmai Pindi, Mohd Ahsan, Giulia Palermo, Miłosz Wieczór

## Abstract

The recently discovered TIGR-Tas family of RNA-guided DNA nucleases offers a compact and programmable alternative to CRISPR-associated effectors, distinguished by discontinuous guide sequences and protospacer-adjacent motif (PAM)-independent target recognition. However, the dynamics underlying complex assembly, DNA recognition, and catalytic function remain poorly understood. Here, we employ extensive all-atom molecular dynamics simulations to investigate the conformational and mechanistic landscape of the Thermoproteota archaeon nuclease TaTasR across distinct functional states, from the apo dimer to the post-cleavage complex. We identify a previously uncharacterized compact apo conformation stabilized by alternative interactions between the catalytic RuvC domain and the coiled-coil region. Sequential association of guide RNA, magnesium ions, and target DNA progressively reorganizes interdomain coupling and constrains the orientation of the catalytic domains. Steered DNA dissociation simulations reveal extensive duplex untwisting and suggest a partially unwound intermediate potentially involved in sequence interrogation. Simulations of RNA:DNA mismatches further demonstrate that alterations in the local RuvC-DNA contact network, rather than the overall magnitude of nucleic acid distortion, correlate with experimentally observed nickase activity. Finally, analysis of the RNA:DNA hybrids reveals localized conformational strain, while enhanced-sampling simulations suggest that cleavage and magnesium dissociation favor subsequent strand rearrangement toward DNA:DNA duplex reformation. Together, these findings provide a molecular framework linking nucleic acid-dependent conformational remodeling, mismatch sensitivity, and post-cleavage rearrangements in TasR, offering mechanistic insights that may inform future investigations and engineering of TIGR-Tas nucleases.

## Introduction

The revolutionary discovery of the CRISPR-Cas system, and its subsequent application as a programmable tool in molecular biotechnology and gene therapy, served as an important reminder that microbial genomes remain a treasure trove of intricate and useful molecular machines [1,2]. As the era of large-scale metagenomics continues to yield more data [3,4], the seemingly singular discoveries start to organize into families. Recently, a phylogenetic exploration of the RNA-interacting region of Cas9 led to the discovery of the TIGR-Tas family of RNA-guided DNA nucleases [5]. Despite certain similarities to CRISPR, including a genomic array of DNA sequences targeted for cleavage and an RNA-guided effector molecule, TIGR is characterized by clearly distinct features that in many ways favor its effectors as tools for molecular biology. Most importantly, the nucleotide sequence of the guide RNA that determines complementarity is split into two 9-nt spacer motifs separated by a box C/D repeat. This means that the target sequence never appears continuously on the chromosome, obviating the need for PAM recognition typical for Cas9. The protein effector, the TasR nuclease, functions as a homodimer with each monomer composed of 331 amino acids, that is, at ca. 25% of the length of Cas9 (see Fig. 1A), making delivery feasible even with small adenoviral vectors. Under specific circumstances, the two catalytic sites were also observed to operate independently, switching between endonuclease and nickase activity. Finally, the largely modular domain architecture that can be swapped and altered in homologs points to a potentially expandable functional landscape, with sequence recognition and enzymatic activity functionally separated [5].

**Fig. 1.**
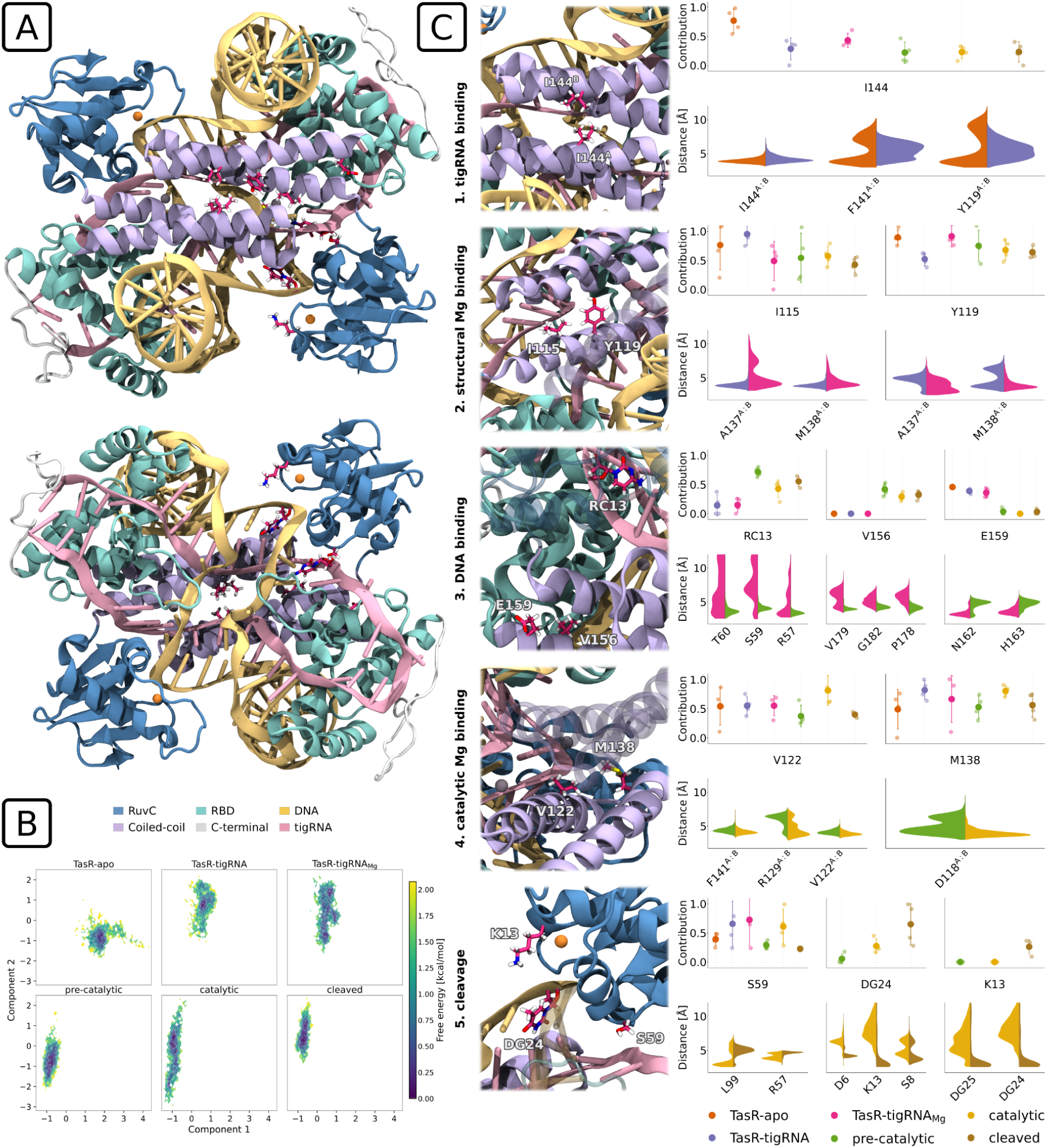
Functional evolution of the contact space along the assembly/cleavage pathway. (A) Top and bottom views of the full complex in the catalytic state, highlighting domains and functionally important residues. (B) Free energy landscapes representing the protein contact space projected on the two main components defined by kernel PCA (kPCA), calculated from a protein-only metatrajectory. (C) Residues classified as functionally important for consecutive transitions through both allosteric and distance-based criteria.

To elaborate on the last point, recently discovered homologs of TasR, the IS110/IS621 family of integrases [6–8], illustrate how higher-order organization can provide another level of control of molecular function, coordinating two nucleases to perform DSB-free insertion into chromosomal DNA. More canonical box C/D ribonucleoproteins, such as Nop5, employ yet another strategy by outsourcing the enzymatic activity to a separate protein -e.g., Nop1 or fibrillarin -allowing for more complex processing when a heterodimer can harbor two different effectors [9,10]. Indeed, the Nop5 RNA-binding template has been reused multiple times across evolution from rRNA maturation to the spliceosome, showing a high degree of functional and structural adaptability [7].

However, the promise of expanding the functional repertoire of TasR crucially depends on mechanistic insights into its molecular determinants of binding, sequence discrimination, and enzymatic activity. As highlighted by the history of development of novel Cas9 or Cas12 variants, many early issues could be addressed or explained through rational design, structure engineering, inverse folding, and simulation methods [11–15]. In early assays, genome editing efficiency with TaTasR was low, and many subtle effects -such as the impact of mismatches on cleavage efficiency -could not be rationalized beyond pointing to general trends [5]. Moreover, the determination of a single post-cleavage structure limits the insight into the conformational landscape sampled by TaTasR as the active complex assembles, from a protein dimer to a TaTasR-tigRNA complex to the catalytically competent form, not to mention intermediates explored during target search or product release.

Crucially, insights into the mechanics of TasR can generalize to many box C/D RNPs and homologs, as the molecular details of sequence recognition, binding specificity, and coordinated enzymatic activity remain largely unexplored beyond static structures, aside from a handful of notable exceptions [16–18]. The diverse roles of these modular “molecular platforms” in cell biology are being constantly expanded by new discoveries, ranging from their canonical involvement in site-specific 2′-O-methylation [19,20] and pre-rRNA processing during ribosome assembly [21,22], to broader regulatory functions in snRNA modification, alternative splicing, and transcriptome regulation [23–26], as well as emerging non-canonical roles in nuclear gene regulation and chromatin-associated processes [27,28]. Recent structural insights into the closest families of TasR homologs, nuclease-less TasA and TasH where RuvC is replaced with an HNH domain, have also shed light on both conserved and variable molecular features of TIGR-Tas systems, as well as the level of conformational heterogeneity found at earlier stages of complex formation [29–31].

In this contribution, we present a comprehensive mechanistic picture of the stepwise changes in the stoichiometry of the TaTasR complex, from the apo form through assembly and catalysis to product release. We characterize the reorganization induced by consecutive molecular events, including the binding of nucleic acids, coordination of magnesium ions or nucleolytic cleavage, including a thorough rewiring of allosteric communication, consistent changes in the apo form that are not revealed by structure prediction engines, and contact patterns that reveal the fundamental structural role of magnesium. We identify key previously unobserved intermediates relevant for binding and sequence interrogation, crucial for understanding the evolutionary forces that shape the whole family of TIGR-Tas nucleases. Our analyses pinpoint and quantify the strain energy stored in the RNA:DNA hybrid, showing how the subsequent product release is facilitated by the protein-induced distortion. Together, these insights provide a solid foundation for the future study, redesign and contextualization of TIGR-Tas nucleases, including their counterpart across the tree of life.

## Results & Discussion

### Nucleic acids progressively constrain the conformational landscape and catalytic-domain orientation of TaTasR

To establish the mechanical properties of TaTasR along the entire functional pathway from the apo to the cleaved stage, we first performed four 5-µs replicas of TaTasR in 6 stoichiometric states (see Methods for details): TasR-apo, TasR-tigRNA, TasR-tigRNA_Mg_, pre-catalytic, catalytic, and cleaved. We then combined an analysis of information-theoretic residue couplings with explainable feature identification to understand global conformational shifts and locate residue-level changes co-occurring with binding or cleavage events.

We used symmetry-adapted kPCA with binary contacts (Fig. 1B) as implemented in mdxplain [32] to characterize the ensembles at distinct stages along the assembly/cleavage pathway; we found similarity-based kPCA to be better suited than regular PCA to describe highly non-linear trends typical of flexible domain movements. Here, drastic changes can first be observed upon RNA binding, from a broad distribution characterizing the apo dimer to a better-defined ensemble constrained by the bound tigRNA; the structural Mg^2+^ does not change the global contact pattern, instead stabilizing a subset of already accessible conformations. The subsequent DNA binding shifts the distributions along PC1 across the catalytic substates, indicating the presence of a gradual shift in populations correlating with the progression of the chemical step and possible associated redistribution of strain.

To pinpoint protein regions that most respond to the stoichiometric and chemical steps, we identified residues with the most consistent changes in allosteric coupling and distance distributions, shown in the structural context in Fig. 1C and detailed in Table S1. The results demonstrate that tigRNA binding stabilizes the otherwise bimodal coiled-coil geometry around I144, with the initially strong mechanical coupling rewired through RNA-based contacts. The binding of structural Mg^2+^ ions tightens the packing around Y119 at the expense of I115, possibly reinforcing the core coiled-coil region for the subsequent binding and prying open a DNA molecule. At the same time, the ions ensure a tightly packed protein-RNA interface that otherwise tends to loosen or even detach from the coiled coil: the 1.9 nm RNA-binding domain (RBD) displacement, observed in one TasR-tigRNA replica, in fact matches the 1.2-2.0 nm range reported in similar alternative structures of TasH [29,31] (see Fig. S3). The incoming DNA provides another layer of mechanical restraint, most notably fixing the RuvC-RNA-DNA interface around T60 and coupling the DNA-binding interface to the central domain via V156, simultaneously disrupting the contact network of neighboring E159. Intriguingly, the catalytic magnesium ions transmit the strain through the coiled-coil domain via V122, raising the possibility of partial information transfer between the two sites in the pre-catalytic state; finally, the cleaved DNA strongly engages K13 while losing the anchor at S59, preparing the system for product release.

To complement this picture with global changes in allosteric wiring, we analyzed trends in inter-community coupling along the functional pathway. As shown in Fig. 2, the allosteric couplings in TaTasR become significantly rewired upon the progression of the complex assembly. Consistently with the above observations, the presence of RNA, magnesium, and DNA gradually removes dynamic protein-protein coupling, indicating that the nucleic acid component assumes an active role in the mechanical reorganization of the main axis of the complex away from the central pair of coiled-coil domains capped by the RBDs (Fig. 2A, left). At the same time, the dynamic correlation increases between the peripheral RuvC domain and the core of the complex (Fig. 2A, center/right), highlighting the increasing precision with which the catalytic domain is positioned at, and coupled to, the scissile phosphate and its immediate environment.

**Fig. 2.**
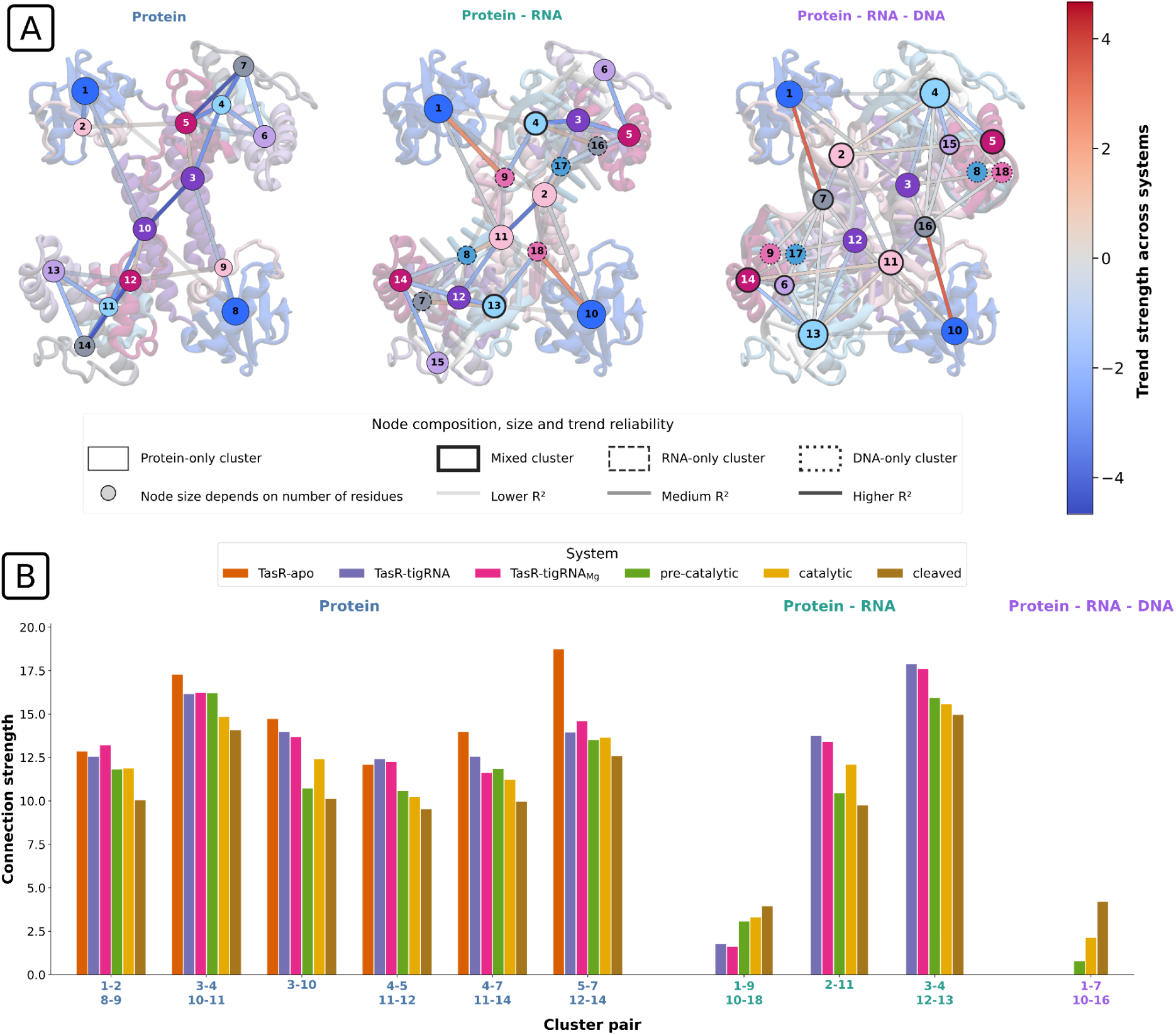
Allosteric rewiring of the TaTasR complex during assembly and cleavage. (A) Trends in connection strengths between tightly coupled communities, color-coded to reflect consistent changes along the assembly/cleavage pathway. (B) Connection strengths between selected communities in the 6 complex stoichiometries analyzed in this study. See Fig. S1 and Fig. S2 for a complete set of allosteric graphs and connection strengths.

### TasR-apo forms a distinctive dimer geometry stabilized by a promiscuous hotspot

The catalytic RuvC domain is distinctly modular and can move largely independently of the coiled-coil/RBD core, as highlighted by a recent structural study of HNH-containing TasH that did not resolve the domain when one or two DNA strands were missing [29]. This prompted us to characterize the flexibility and orientational preference of RuvC in all analyzed states. To this end, we calculated the most informative Euler angles relative to the experimentally resolved orientation, shown in Fig. 3 and Fig. S4. To our surprise, we observed an unexpectedly strong tendency to assume a consistent geometry in the apo form, where the flexible linker connecting RuvC to the coiled-coil domain (residues 100-107) docks to the tip of the coiled-coil domain of the opposite chain (residues 131-134), causing RuvC to flip by close to 180°. As a result, the stabilized dimer assumes a more compact form, with the relative orientation of the RuvC domain more stable than could be expected from initial dynamics of TasR-apo (Fig. 3B).

**Fig. 3.**
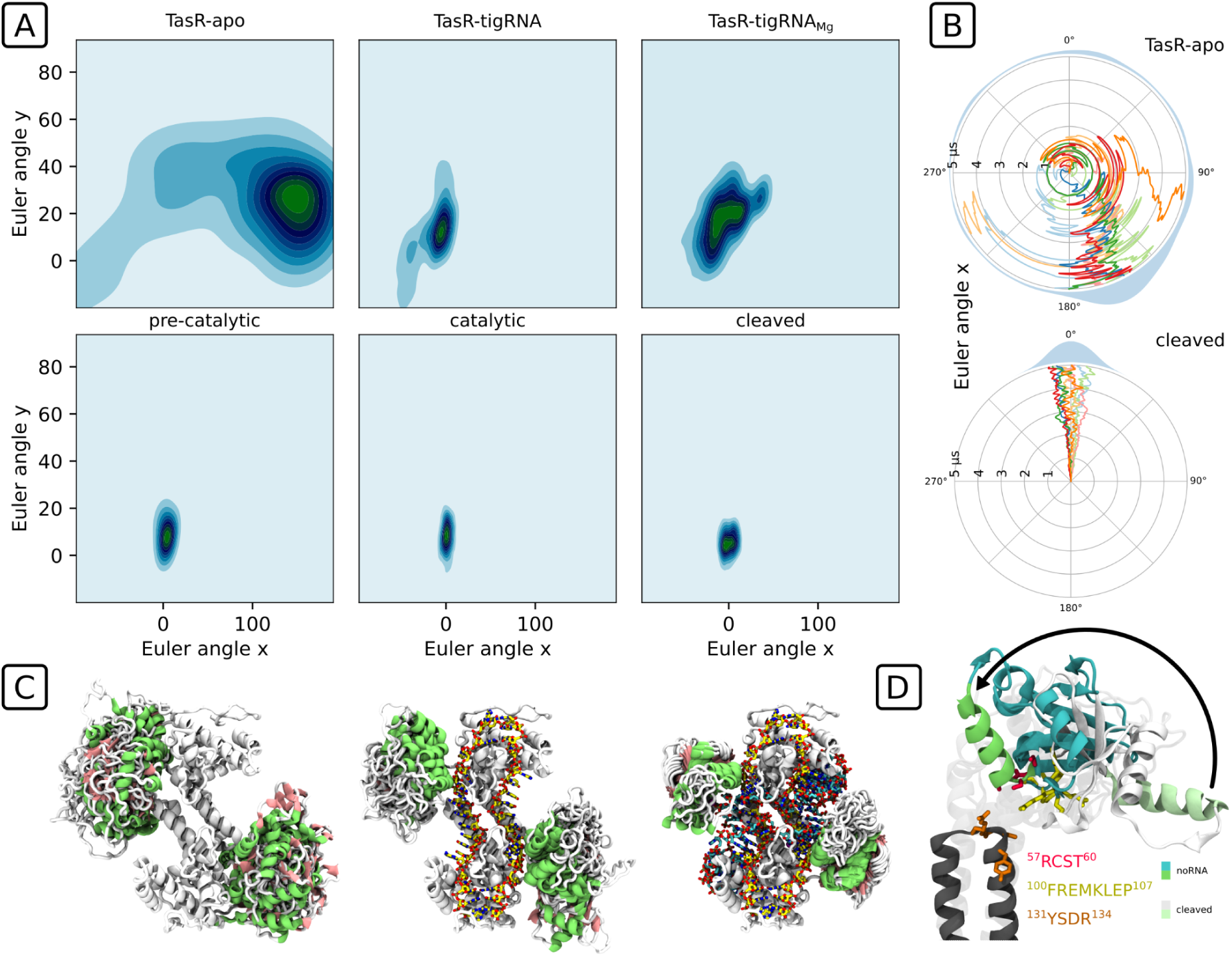
Conformational dynamics of the catalytic RuvC domains. (A) Rotation of RuvC with respect to its initial orientation around axes X and Y in equilibrium simulations; coiled-coil axis was aligned along Y, and dsDNA axes along Z. (B) Temporal evolution of the 1st Euler angle in the absence of RNA (top) and the fully assembled post-cleavage complex (bottom). (C) Ensemble views of the RuvC domain displaying its mobility in the apo (left), RNA-bound (center) and cleaved (right) forms. α-helices are shown in green and β-sheets in pink. (D) Visualization of the near-180° rotation driven by residue clusters highlighted in licorice view. White-mint corresponds to the post-cleavage form, cyan-lime - to the apo form. The tip of the other coiled-coil chain is shown in black.

Despite the consistent shift in orientation, we realized that the alternative interface is not stabilized by a single set of residue pairs, but rather by electrostatic complementarity, planar moieties, and several interchangeable hydrogen bonds (^131^YSDR^134^ loop vs ^57^RCST^60^ sheet and ^100^FREMKLEP^107^ sheet/linker; see Fig. 3D). Given that the coiled-coil dimerization interface is limited in size, and the binding of the structural magnesium ion is contingent on the presence of tigRNA, we propose that this additional dimerization interface stabilizes TaTasR dimers prior to the binding of tigRNA; indeed, the aforementioned study confirmed that while HNH-bearing SpTasH exists in solution as a monomer, TaTasR dimerizes even in the absence of tigRNA [29]. Interestingly, in the absence of an experimentally resolved apo form, even cutting-edge structure prediction methods such as AlphaFold3 do not predict the observed conformational change, demonstrating the unparalleled capability of molecular simulations to deliver such insights.

As further evident from Fig. 3A,C and Fig. S4-6, the tigRNA molecule stabilizes the near-catalytic orientation in a ternary complex by engaging the alternative interface, but RuvC remains flexible in the absence of its target DNA molecule. Only the eventual binding of DNA, and in particular the presence of the catalytic magnesium, strongly aligns RuvC to its experimentally resolved reference orientation.

### DNA dissociation reveals structural rearrangements and intermediates involved in target recognition

To gain insights into the multistage process of binding target DNA by the TasR-tigRNA complex, we performed 8 slow steered-MD simulations along a minimally biased, contact-based collective variable that allowed to consistently drive the system towards a fully reconstituted dsDNA endpoint. While we did not expect the unbinding trajectories to precisely recapitulate the reverse process of DNA binding, they nevertheless provide a wealth of unprecedented mechanistic insight into the intermediate steps of complex formation, prompting us to explicitly analyze and discuss the mechanics of binding in the paragraphs below.

Firstly, the steered trajectories for the first time dynamically illustrate the amount of DNA untwisting that needs to occur along the path between initial contact and full complex formation. As shown in Fig. 4A and Fig. S8, each DNA arm twists by > 180° when central dsDNA base pairs form, adding up to a ca. 360° twist (corresponding to ca. 11 base pairs at canonical 33° per pair). This untwisting produces 18 unpaired DNA bases in the full complex, consistent with only partial helix-like geometry in the RNA:DNA hybrid. A major challenge for future studies is to establish which attractive protein-DNA interactions are able to stabilize binding intermediates that “pry open” and unwind the dsDNA structure before the first complementary RNA:DNA contacts can be made.

**Fig. 4.**
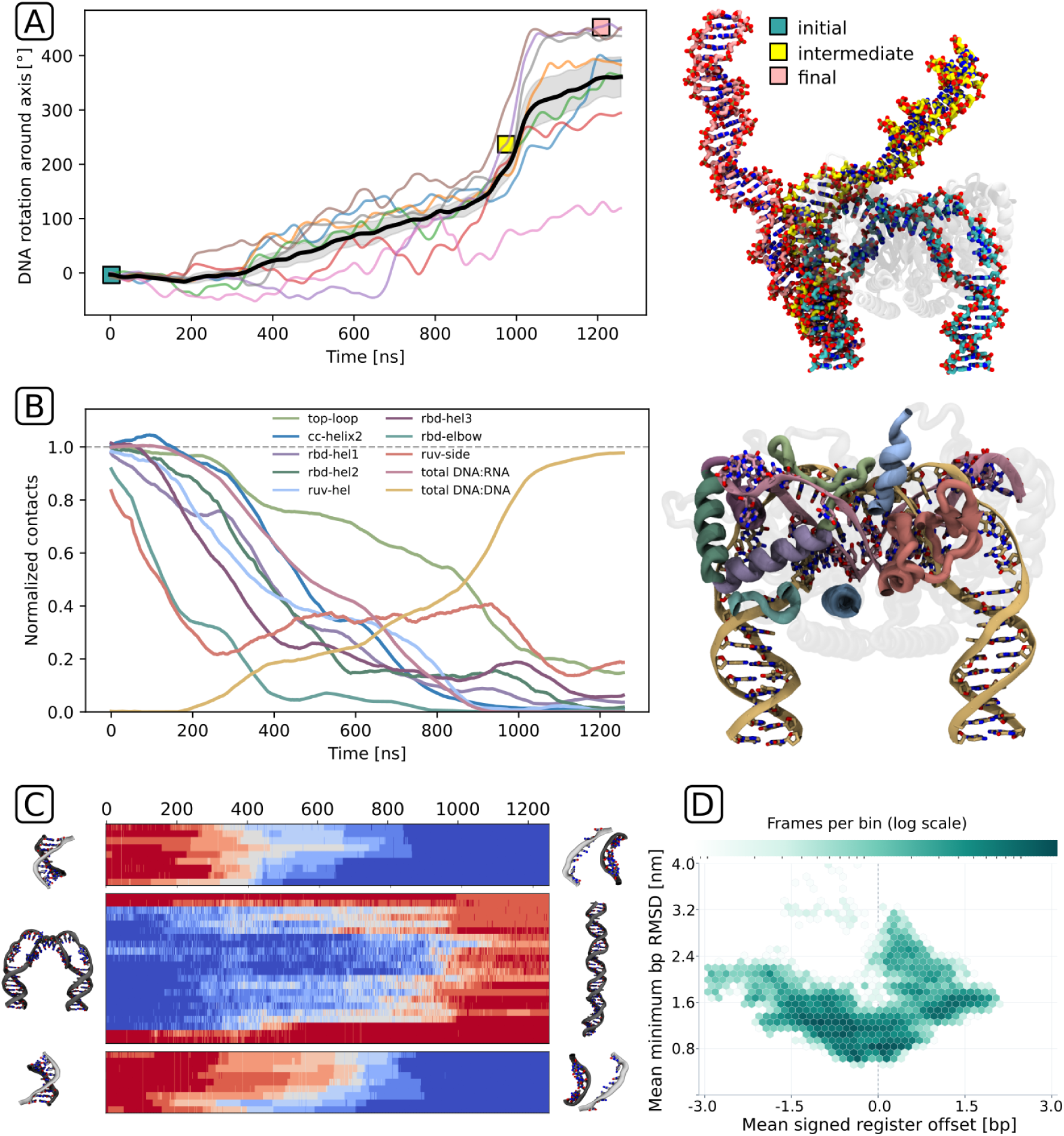
Complete unbinding of DNA from the pre-catalytic complex. (A) Gradual untwisting of the DNA during unbinding, with the initial, intermediate and final state overlaid on the structure of the complex. (B) Normalized sequential loss and gain of contacts between DNA and individual system components, color-coded correspondingly on the structure (right); see Fig. S7 for region definitions. (C) Normalized loss and gain of Watson-Crick hydrogen bonds in the RNA:DNA hybrid (top/bottom panels) and the DNA:DNA duplex (middle panel), averaged over 8 replicas; red corresponds to all h-bonds formed, and blue broken. (D) Mean register shifts in the 16 equilibrium simulations of the “scanning” state. Signed register shifts are calculated as the mean index shift of the lowest-RMSD base pair in the reference structure over all but 3 terminal DNA base pairs.

The steered trajectories also reveal the presence of a broadly defined intermediate “scanning” state, present from the early rupture of the RNA:DNA hybrid to the rehybridization of DNA:DNA Watson-Crick pairs (Fig. 4C). In this geometry, selected unpaired DNA bases point towards the interior of the complex, where -in the absence of the external potential -they could freely sample RNA:DNA contacts to determine sequence complementarity. At the same time, this pre-bound complex is perfectly capable of slowly diffusing along the DNA strand, as the free energy cost of opening a base pair on one side is roughly equivalent to the free energy gain of closing one on the opposite side. To further characterize this state, we launched 16 1-µs equilibrium trajectories from snapshots taken 50 or 100 ns after the full loss of RNA:DNA contacts. An analysis of mean register shifts, shown in Fig. 4D, reveals that the intermediate state is indeed capable of sampling up to 2 bp away from the reference bound state, confirming the feasibility of local search.

The equilibrium simulations also allowed us to observe 2 partial rebinding events (see Fig. S9) where the spontaneous rehybridization follows a zipper-like pairing sequence, starting in the 3 pairs closest to the dyad region and propagating outward; here, “seed” residues 5-6 base pairs away from the dyad -defined in the original report as ones that prevent cleavage of both strands if not paired [5] -likely define a transition state, allowing the cooperative transition to propagate towards the end. However, we defer a systematic study of sequence search and RNA:DNA hybridization to a future article.

An analysis of final unbound geometries of dsDNA highlights another open question regarding DNA binding by TaTasR: the existence of multiple possible sites of initial binding. In principle, the formation of a full complex can start from several different encounter geometries, with DNA bound to the side of the dimer, at an angle, or symmetrically, in the middle between the two RBDs (see Fig. S10). These options do not have to be exclusive, as multiple mechanisms can coexist, but the requirement of untwisting and prying the helix open strongly suggests at least two initial high-affinity contact points that drive DNA melting before all final contacts can be established. These are suggested by the analysis of changes in contacts between DNA and different regions of the complex (Fig. 4BC and Fig. S11, looking from right to left), where the central loop engages first, followed by the coiled-coil helix on either side (olive and blue in Fig. 4B). Once the guide RNA engages the DNA, two RBD helices and the helical portion of RuvC can establish proper contacts with the DNA. Another portion of the RBD (helix 3 and elbow) would then stabilize the bound conformation, with the side of the RBD providing only marginal stabilization. However, we again defer to a future study to establish the full binding sequence, here limiting ourselves to an enumeration of clear trends of plausible mechanistic relevance.

### Local RNA:DNA mismatches perturb the organization of the RuvC-DNA interface in a position-dependent manner

The original study by Faure et al. [5] classified RNA:DNA pairs in TaTasR as “nickase” if a mismatch prevents the cleavage of one DNA strand, or “seed” if a mismatch prevents the DNA cleavage of both. Although alternative routes to engineering the nickase activity have been proposed [29,30], it is nevertheless key for future applications of TIGR-Tas nucleases to understand the mechanistic origin of this altered activity specifically induced by localized mismatches. To this end, we performed long (2 replicas x 3.5 µs) equilibrium simulations of all the complexes featuring a single-residue RNA:DNA mismatch on the uncleaved DNA strand, and removed the catalytic magnesium to avoid the bias in positioning induced by strong electrostatic contacts. Although mismatches at positions 3-6, 9, 11, 14-15 produce no cleavage in both DNA strands, we decided to simulate them to observe whether the functional impairment can be explained by a concerted disruption of two interfaces or rather by abolished DNA binding.

Fig. 5A shows that the identification of significantly perturbed contact networks in the pre-catalytic complex is sufficient to explain both nickase mutations, indicating that the mechanistic origin of the observed lack of catalytic activity can be traced back to an altered catalytic interface. At both nickase positions 7 and 12, the mismatch places two pyrimidines facing each other at an outwardly bending segment of the RNA:DNA hybrid. Interestingly, though, the mismatches at these two positions introduce a relatively minor distortion to the structure of the nucleic acid compared to mismatches at neighboring sites (Fig. 5B and Fig. S12, Fig. S13); when other mismatches induce a large distortion at other “active” sites, it is accommodated within the local environment without disrupting the catalytic interface. This suggests that it is the location, and not the magnitude, of the perturbation that abolishes the catalytic activity, at least as long as full complex formation is not disrupted.

**Fig. 5.**
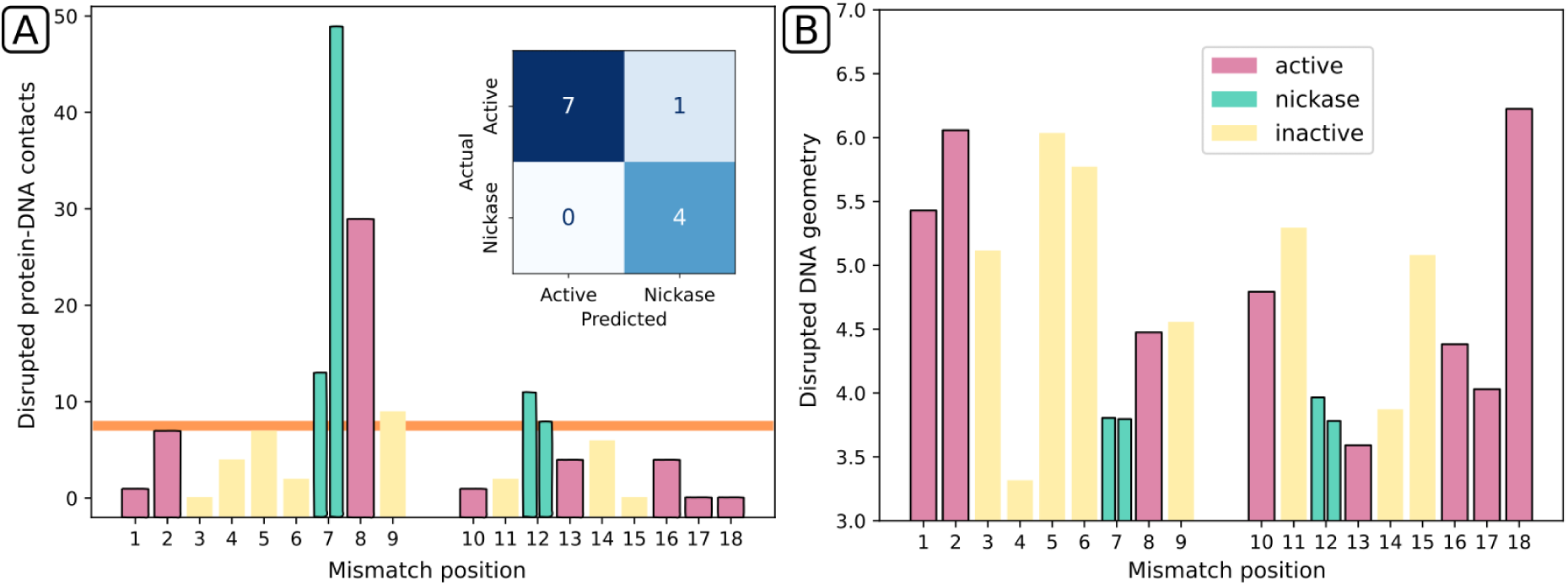
Predicting nickase activity from mismatch-carrying ensembles. (A) The number of consistently disrupted RuvC-DNA contacts on the side directly facing the mismatched residue. The orange bar represents the decision boundary for the identification of disrupted cleavage activity. (B) The global magnitude of structural distortion of six helical parameters of the RNA:DNA hybrid in standard deviation units at the side containing the mismatched residue.

At the same time, the lack of observable disruptive effect on the “seed” mismatches strongly indicates that the full abolition of nuclease function in these systems stems from abolished formation of the RNA:DNA hybrid, most likely interrupting the zipper-like complex formation at the “sampling” stage observed in our steered MD simulations (see Fig. S9).

### The strain stored in the RNA:DNA hybrid primes the enzyme for product release

We hypothesized that the protein-induced distortion of the duplex is first partially relaxed upon nucleolytic cleavage to drive the chemical step, and subsequently facilitates the release of the cleaved product -an effect adjustable over the course of evolution to optimize rates of unbinding and mismatch tolerance. To quantify this distortion, we used a variant of the harmonic Hamiltonian first proposed by Olson et al. [33] to calculate the amount of strain stored in the two RNA:DNA hybrids formed on the complementary sequences.

This proposed pattern is indeed observed on side A, where ca. 9 kcal/mol is accumulated in the magnesium-free complex (see Fig. 6), followed by the injection of an additional 6 kcal/mol of strain after Mg^2+^ binding and removal of 2 kcal/mol after nucleolytic cleavage. On the opposite side B, however, all 3 states store ca. 6 kcal/mol of strain compared to the free hybrid duplex, suggesting that trends cannot be generalized across all sequences and could present another layer of optimization available to evolution. We point out that the strain was sufficient to reversibly break base-pairing in two equilibrium replicas (one on each side; see Fig. S14), indicative of the marginal stability of the protein-embedded RNA:DNA hybrid.

**Fig. 6.**
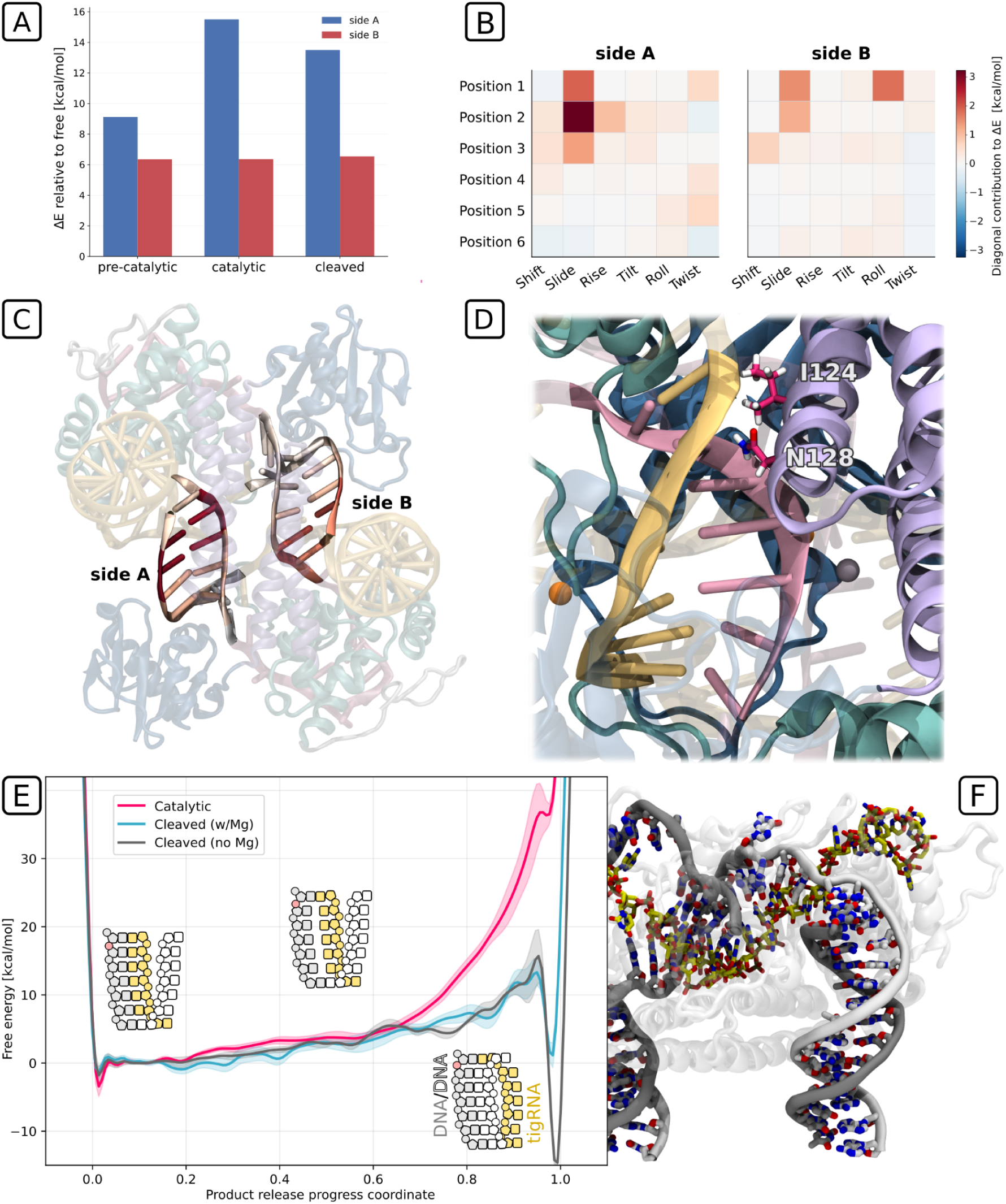
Energy storage and release in the strained RNA:DNA hybrid. (A) Total harmonic strain accumulated in both duplexes across 3 catalytic stages, using the unrestrained hybrid as a reference. (B) Localization of the strain in the space of helical parameters. (C) The localization of the strain in the RNA:DNA hybrid. (D) The local environment of the RNA:DNA hybrid responsible for the generation of strain. (E) Free energy profiles for the product release, from an intact RNA:DNA hybrid at ξ=0 to a full DNA duplex at ξ=1. (F) View of the reassembled DNA duplex, with the sticky-end overhang (white chain) still bound by the lid-like central loop of TaTasR.

We then decomposed the accumulated strain into individual components, and observed that it primarily corresponds to uncorrelated changes in the helical parameters (see Fig. 6BC and Fig. S15). The trends were consistently dominated by a perturbation in slide at positions 1 and 2, both involving the most conserved spacer base pair C8:DG26 [5]. The consecutive slide values anticorrelate, consistent with a wobbly bimodal position induced by the protein interface. Indeed, as shown in Fig. 6D, the side chains of the neighboring residues I124 and N128 -both among the top 8 conserved residues in the coiled-coil -insert into the minor groove, inducing the local distortion. Other sequence-dependent perturbations tend to accumulate in the same part of the duplex (slide at 3A, rise at 2A; roll at 1B, shift at 3B in Fig. 6B), consistent with a preferential direction for opening when product release is due.

To investigate the thermodynamics of DNA release from the cleaved state, we performed multiple-walker metadynamics in 3 distinct states: (1) the catalytic state where the DNA strand remains continuous; (2) the cleaved state with the catalytic magnesium still bound; (3) the cleaved state lacking the catalytic magnesium. In all cases, we utilized a contact-based collective variable that unambiguously defines two end states: the initial RNA:DNA hybrid with the displaced DNA strand, and the final DNA:DNA duplex with the displaced ssRNA strand, corresponding to values 0 and 1 in Fig. 6E.

As shown in the figure, spontaneous release of ssDNA from the fully formed complex is extremely unlikely (>30 kcal/mol), giving the catalytic domain ample time to perform the cleavage. Once the cleavage occurs, product release becomes much more plausible, with a modest free energy barrier of ca. 12-15 kcal/mol, but the process remains reversible with a total free energy close to 0 due to the binding of the catalytic Mg^2+^ to the 5’ phosphate. Only when the magnesium ion unbinds can the reaction proceed to completion, resulting in a stable DNA duplex whose release will eventually be entropically driven when the sticky ends detach from the central DNA binding site.

In mechanistic terms, the release proceeds sequentially despite the combination of two sets of contacts in a single collective variable: the initial loss of RNA:DNA contacts is followed by the reestablishment of DNA:DNA ones (see Fig. S16). This means that the low energetic cost of moving from 0 to 0.5 on the free energy plot is indicative of marginal stability of the fully-paired RNA:DNA hybrid, consistently with the notion of accumulated strain favoring the subsequent release as described above. A direct comparison of the PMFs with the corresponding partial base-pair dissociation within a free RNA:DNA hybrid (see Fig. S17) unambiguously illustrates this point: the initial breaking of Watson-Crick pairing in the hybrid incurs a free energy cost of ca. 10 kcal/mol, compared to ca. 2-3 kcal/mol inside the protein-bound complex.

## Conclusions

In our study, we identify for the first time a number of dynamical mechanistic features that likely extend to the entire family of TIGR-Tas nucleases. Perhaps most importantly, the discovery of the intermediate state between the melting of the central DNA:DNA duplex and the formation of the RNA:DNA hybrid clearly reveals the most plausible mechanism of sequence recognition, in which the dissociated DNA strands can freely pair with exposed RNA bases to determine complementarity; at the same time, the two sides of the DNA duplex can unwind and pair in a coordinated manner at essentially zero thermodynamic cost in order for the complex to scan for its target sequence. The alternative sequence search mechanism -binding to a random stretch of DNA and prying the duplex open just to sample one short sequence -appears so time-inefficient that the “sliding” mechanism is very likely preferred in reality. Based on the observed sequences of unbinding and rebinding (see Fig. 4 and Fig. S9), recognition likely proceeds outwards from the center of the complementarity-determining region in a zipper-like manner, thus explaining the nature of the experimentally determined “seed” region. While the details of this process remain to be established, this unprecedented insight allows, e.g., the identification of structural determinants of 1D-vs-3D balance during sequence search, paving the way for future functional optimization.

The characterization of the nucleic acids at different stages of complex formation also reveals important features and constraints that characterize TaTasR function. For example, the extreme degree of DNA untwisting during binding likely creates a preference for certain sequence contexts in which the initial unwinding occurs, as different sequences are known to yield to e.g. negative supercoiling [34] at different rates. In a similar vein, the localized storage of strain in the RNA:DNA hybrid infuses sequence-dependence into the rate of product release, as different sequences are characterized by different responses to the protein-induced geometrical constraint [35–37]. Finally, it is an intriguing possibility to consider whether product release also depends on Mg^2+^ concentrations, as known magnesium force field deficiencies prevent simulations alone from answering these questions in a decisive manner.

The surprising discovery of the stabilized apo form of the TaTasR dimer in long equilibrium simulations is another testament to the predictive power of molecular simulations. The apo dimeric form is a distinct feature of TaTasR compared to TasH, but could not be explained with e.g. AlphaFold3, predicting a holo-like geometry in the absence of tigRNA. In contrast, unbiased simulations consistently converged on an apo geometry where RuvC docks to the opposing coiled-coil domain, with a promiscuous hotspot stabilizing the otherwise minimal dimer interface.

We finally highlight the structural role played by both the RNA and DNA nucleic acid components in the ribonucleoprotein complex. The initial binding of tigRNA to the apo form drastically reorganizes the conformational dynamics of the catalytic RuvC domain, nudging RuvC towards its catalytically competent conformation but retaining relative flexibility. The tigRNA molecule also creates a binding site for magnesium, which keeps the complex in an extended rather than collapsed state; our simulations also recapitulate the extent of conformational rearrangement found in the experimentally resolved ternary Tas-tigRNA complexes. It’s not until target DNA binding, however, that RuvC can strongly lock into its position. This locked-in state is crucially vulnerable to disruption by individual RNA:DNA mismatches, thereby limiting off-target cleavage and providing a “quality-control” mechanism based on simple but sensitive steric compatibility. Here again, the driving forces aligning the domain in place have to satisfy opposing functional constraints: be strong enough to perform cleavage efficiently, but fragile enough to yield upon local structural perturbations. We believe that this gradual mechanistic reorientation of the complex, from the RuvC-RuvC axis in the apo form to the RuvC-RNA:DNA interface in the fully assembled form, provides a flexible means of fine-tuning this sensitivity across functional requirements.

## Methods

### Equilibrium simulations of systems along the assembly/cleavage pathway

Starting from the original PDB entry 9MTY, we built 6 systems representing intermediate species along the catalytic pathway that underwent long equilibrium simulations. These respective systems corresponded to: (1) the **cleaved** state seen in the PDB structure; (2) the **catalytic** state where the DNA strands are rejoined; (3) the **pre-catalytic** state obtained from (2) by the removal of catalytic magnesium ions; (4) **TasR-tigRNA_Mg_**, the pre-DNA binding state where only the tigRNA and the two structural magnesium ions are bound to TasR; (5) **TasR-tigRNA**, same as (4) but without the structural magnesium ions; (6) the **TasR-apo** state featuring the protein component only. System (2) was obtained from (1) by manually adjusting atoms around the originally cleaved bond, and systems (3-6) were obtained by removing components from (2). Every system was pre-equilibrated for 1 ns with position restraints on all heavy atoms, and four 5-µs replicas were collected per system (120 µs in total).

### Equilibrium simulations of systems featuring RNA:DNA mismatches

To investigate the effect of RNA:DNA mismatches, we added another 18 systems featuring transversions identical to the ones reported experimentally by Faure et al. [5], based on the pre-catalytic system, i.e. devoid of the catalytic magnesium (number 3 above). X3DNA [38] was used to introduce the mutations. Here, two 3.5-µs replicas were collected per system, with the nickase variant (positions 7 and 12 in Fig. 5) simulated in two sets of two replicas. The total simulation time was 140 µs.

### Reparameterization of the carboxylate-magnesium parameters

Having initially observed progressive disruption of the DNA-RuvC interface due to hypervalent binding of the magnesium ion to protein carboxylate groups, we evaluated the strength of the uMg-COO- interaction in the micro-Mg model developed by Schwierz [39] (mind a correction to an incorrectly stated scaling parameter λ_σ_^RNA^). Notably, while the model features specific corrections for phosphate and RNA residues, no correction is applied by default to carboxylate atoms, resulting in a drastic overstabilization of the bound complex by ca. 6 kcal/mol (see Fig. S18). We followed the procedure from [40] and by setting the uMg-O2 non-bonded Lennard-Jones parameters to their optimized values (σ_Mg-O_ = 0.2287273 nm; ε_Mg-O_ = 7.010473 kJ/mol), we reduced the strength of the interaction to 1.7 kcal/mol, close to the experimentally reported value of 1.3 kcal/mol [41], see Fig. S18. Consequently, this correction was employed in all equilibrium simulations reported here with the DE Shaw force field. All targeted force field modifications were introduced with Gromologist [42].

### Choice of force field combination for RNP simulation

Initially, two force field combinations were explored: (1) amber99SB-ILDN [43] for protein, chiOL3 [44] for RNA, TIP3P water [45], parmbsc1 [46] for DNA, and Allnér-Villa parameters for magnesium [47]; and (2) amber99-disp [48] for protein, D. E. Shaw’s 2017 RNA model [49] and TIP4P-D [50] water model, parmbsc1 for DNA, and Schwierz’s µMg parameters for magnesium [39]. After comparing both models in 2 replicas over a length of 1 µs, option (2) was chosen for the long-scale simulations (see RMSF plots in Fig. S19); while the two models yielded similar profiles for strictly folded/static structures, internal benchmarks of homopolymeric and tetrameric ssRNA systems indicated option (2) as offering less collapse-prone description of flexible and unstructured regions, which translated into broader sampling of alternative conformations in DNA-free systems. All simulations were performed in GROMACS 2024.3 [51] (with PLUMED 2.9 [52] whenever external forces were applied). Standard simulation setup included a periodic dodecahedral box with a box vector of ca. 12.1 nm, 0.15 M concentration of KCl, the use of PME for handling electrostatics, a 1.2-nm van der Waals cutoff with the Force-switch modifier, the v-rescale and C-rescale (Bussi) thermostat and barostat [53,54] with standard reference values of 298 K and 1 atm. The systems solvated with the 4-point water model contained between 161,310 and 165,143 atoms.

### Allosteric coupling calculations

Allosteric couplings were calculated with Dynamic Network Analysis [55], using adapted versions of the tutorial Jupyter notebooks provided with the tool. However, each run of the method created different community assignments. To create a universal assignment of allosteric communities across all studied systems, we first converted community assignments from all 6 systems (each yielding four 1.25-µs segments times 4 replicas) into binary similarity matrices (S_ij_ = δ_kl_ where k, l are cluster assignments of residues i and j, respectively), and then converted the chain-symmetrized (protein-only systems) or unprocessed (other systems) mean similarity matrix to a unique set of communities by means of hierarchical clustering with distance matrix D = 1 -S (see Fig. S20 and Fig. S21). The strength of inter-community couplings was calculated as the mean sum of inter-residue cross-correlation coefficients between all residues belonging to given two communities. To identify the connections showing the strongest changes along the assembly and cleavage pathway, linear trends in connection strength were calculated across consecutive simulated states. Symmetry-related connections were averaged, and only connections exceeding the minimum strength threshold were considered. Connections with an absolute fitted change of at least 2.4 across the full sequence of states were retained for further residue-level analysis, yielding 10 connections across the three network representations.

### Extraction of interpretable features

We used the standard analysis workflow implemented in mdxplain [32], and adapted it to calculate symmetry-aware kPCA by making the kernel use the lower-distance monomer when computing the Levenshtein distance between any pair of dimers. To identify residues involved in consecutive functional transitions, selected inter-community couplings were decomposed into residue-level contributions by assigning half of each edge weight to each interacting residue and averaging over symmetry-related connections. Contributions were averaged across analysis windows within each replica, and changes between consecutive states were calculated using replicas with matching numerical identifiers. Candidate residues were initially identified based on changes showing the same direction in at least three of four replica comparisons. An unweighted, rule-based ranking was then applied, prioritising the magnitude of the change, its specificity to a given functional transition, and the reproducibility of the contributing residue-residue interactions. Reversal of the change in adjacent transitions, recurrence across different network representations, and agreement with contact features identified in mdxplain decision trees provided additional support. The final set of residues was selected by examining the ranked candidates and their interaction partners, focusing on representative, non-redundant changes relevant to the five functional transitions.

### Orientation of the RuvC domain

The Euler angles were computed by first aligning the coiled-coil region (residues 111 to 158) of all trajectories to a common frame where the coiled coil is aligned with the Y and dsDNA with the Z axis, and subsequently finding the optimal rotation matrix aligning core RuvC residues 10 to 54 onto the reference frame. The rotation about the Z axis was discarded from the visualization as the least informative (see Fig. S4). In both cases, both protein chains were considered as independent samples.

### Simulations of forced DNA unbinding

The non-equilibrium steered MD simulations were performed in eight 1.25-µs replicas using a contact-based collective variable illustrated in Fig. S22. Three types of contacts/distances were considered: (1) protein-DNA contacts that exist at below 0.4 nm in the fully assembled complex (state A); (2) Watson-Crick DNA-DNA or RNA/DNA contacts that exist in either state A, or the reference ideal dsDNA molecule (state B); and (3) phosphate-phosphate distances that change between states A and B (criteria for selection: lower distance < 1.2 nm; change in distance > 0.4 nm). From the initial to final states, type (1) contacts had their distances increased by 0.3 nm to remove contacts without perturbing global geometry, while type (2) and (3) contacts were perturbed from their reference distances in state A to state B. In all cases, the COSINUS switching function was used in Plumed. The time-dependent potential was applied as a semi-harmonic lower wall, acting on the contact coordinate with a force constant of 200 kJ and evolving linearly from being centered at 0 to centering at the maximum number of contacts at 1.0 µs.

### Analysis and classification of RNA:DNA mismatches

The functional impact of mismatched sites was classified based on the cleavage patterns reported in Faure et al. [5]. For the distance-based classification, distributions of all contacts between DNA and RuvC were calculated from all 40 individual replicas of mismatch-containing trajectories, as well as the 4 unmodified, “baseline” replicas of system (3). Candidate pairs were restricted to those with a median distance below 1.0 nm in either the pooled baseline trajectories or either mismatch-containing replica; both replicas of a mismatch-containing system also had to exhibit median-distance shifts of at least 0.05 nm in the same direction relative to the pooled baseline. Differences had to be significant in all eight individual mismatch-baseline comparisons using two-sided Kolmogorov-Smirnov tests, with adjusted p < 0.05 across all candidate-pair comparisons within each system. Final selection required either an absolute median-distance difference of at least 0.6 nm in every comparison or a KS statistic of at least 0.1 in every comparison. The final result was robust to the selection of these two criteria. See Fig. S23 for the distribution of the perturbed distances.

### Helical parameters of nucleic acid complexes and harmonic energy calculation

The identification and quantification of geometric parameters of base pairs (RNA/RNA, DNA/RNA, DNA/DNA) were performed using X3DNA wrapped inside the do_x3dna tool [38,56]. The reference equilibrium simulations of isolated RNA/DNA hybrids were performed (4 replicas x 1 µs) with an extra capping base pair on each side to avoid noise from terminal fraying, with the helical parameter distributions shown in Fig. S24. The force constants for the strain energy calculation (see Fig. S25) were obtained through the inversion of the covariance matrix (covariance only considered between neighboring sites) separately for sides A and B of the RNA:DNA hybrid, following the strategy first introduced by W. Olson [33]. Finally, the energy of each configuration was calculated as the sum of all harmonic energy contributions, also shown decomposed into individual diagonal and off-diagonal terms in Fig. 6B and Fig. S15.

### Free energy calculations for product release

For metadynamics, a conceptually similar setup was employed to define the collective variable; however, only the DNA-RNA and DNA-DNA contacts preceding the cleavage site were selected for swapping (shown in Fig. S22). Multiple-walker well-tempered metadynamics was employed here, with 8 walkers accumulating at least 1.25 µs per walker. The projections on the individual contact maps (Fig. S16) were performed by reweighting the original frames using time-dependent weights calculated by Plumed according to [57].

### Miscellaneous analyses

All remaining analyses, such as reporting the number of contacts over time, were performed with custom scripts using MDTraj [58] and MDAnalysis [59]. All molecular visualizations were performed with VMD for rendering [60] and Molywood for the creation of movies [61].

